# Molecular Structure of high affinity sulfate transporter from endophytic fungus *Serendipita indica*

**DOI:** 10.64898/2026.12.07.771625

**Authors:** Paras Kumar, Meghna Gupta, Janet Finer-Moore, Atul Kumar Johri, Nitesh Kumar Khandelwal, Robert M. Stroud

## Abstract

We report the structures of an H^+^/SO_4_^2-^ (sulfate) symporter SiSulT in apo and sulfate-bound states at 2.96 Å and 2.44 Å resolution. SiSulT is a fungal homolog of the generally anion exchanger SLC26 family. It forms a homodimer, with each protomer comprising 14 transmembrane helices (TMHs) organized into core and gate domains, and a domain-swapped cytosolic STAS domain. In the sulfate-bound structure, SiSulT adopts an intermediate occluded conformation. Six core-domain residues (Q81, Y85, A122, F381, S382, and R383) and an ordered water molecule stabilized by E337 coordinate the sulfate ion. Mutation of these residues substantially impairs sulfate uptake. Substitutions of R383 and E337 result in 80% reductions in transport. Sulfate binding promotes dimer compaction, induces movement of TM1, TM3 and TM10 that narrows the binding pocket and orders two loops of the cytoplasmic STAS-domain (residues 568–579 and 665–690). These loops engage the core and gate domains of the neighboring protomer revealing a role for STAS-domain-mediated interprotomer interactions. This structure provides unique insights into sulfate transport by a fungal homolog of the mammalian SLC26 family, and the yeast Sul1/2. The structures indicate a more substantial regulatory role, plausibly in response to sulfate concentration inside the cell, for the STAS domain than previously recognized in which the cytoplasmic STAS domain loop and the transmembrane domains (TMDs) contribute to coupling conformational transitions in the transporter to substrate import.

**Significance:** We report the structures of a proton driven sulfate symporter from *Serendipita indica* in both the apo (substrate-free) and sulfate-bound states. Comparing these two states provides molecular-level insight into how sulfate is transported and regulated. Sulfate (SO_4_^2-^) is essential to plants and the main form of sulfur that plant roots take up from the soil. The root-colonizing fungus *S. indica* improves sulfate acquisition in maize, especially when sulfur is scarce, through its high-affinity sulfate transporter, SiSulT that is homologous to anion transporters of the SLC26 family. The structure provides added support for a regulatory mechanism of cytoplasmic STAS domains, suggestive of a response to readiness to bring in more sulfate, and restriction of further transport when sulfate becomes too high.

## Introduction

Sulfur is an essential macronutrient required for plant growth and development. Sulfur deficiency can impair chlorophyll accumulation and protein biosynthesis which results in low crop yield (1). Under sulfate-limited conditions, the endophytic fungus *S. indica* facilitates sulfate acquisition from the soil and supplies it to the colonized plant (2). In plants, sulfate is assimilated through its reduction to sulfide, which serves as a precursor for the biosynthesis of cysteine and methionine. Cysteine, in turn, contributes to the production of glutathione, a major cellular antioxidant, and supports the biosynthesis of various sulfur-containing metabolites, including compounds involved in oil and vitamin metabolism. Sulfur also participates in essential cellular processes, including growth, redox homeostasis, detoxification, and post-translational modifications such as protein tyrosine sulfation(2–4). In *S. indica*, expression of *SiSulT* is upregulated under sulfate-limited conditions, particularly when sulfate concentrations fall below 100 µM, highlighting its potential role in sulfate acquisition and homeostasis (2).

SiSulT belongs to the SLC26 family of anion transporters, a broadly conserved family of membrane proteins that mediate the transport or exchange of multiple anionic substrates, including sulfate, chloride, bicarbonate, and oxalate (5). Members of this family exhibit considerable functional diversity, and their transport activities are coupled to distinct ion gradients and transport mechanisms. SiSulT shares sequence similarity with mammalian SLC26 transporters, including ∼33 % sequence identity with human sulfate transporter SLC26A11, and is closely related to the yeast sulfate transporters Sul1 and Sul2 from *Saccharomyces cerevisiae*, with sequence identities of ∼45 % and ∼44 %, respectively. Functional complementation of *S. cerevisiae sul1Δ sul2Δ* mutants by SiSulT supports its role as a proton-driven sulfate symporter (2). It is also homologous to *Arabidopsis thaliana* sulfate transporter SULTR4 in which transport was shown to be non-electrogenic leading to the conclusion that the stoichiometry is 2H^+^ to each SO_4_^2-^ (12).

The SLC26 family encompasses transporters that mediate either electrogenic or electroneutral anion exchange, depending on the transported substrates, coupling stoichiometry, and underlying transport mechanism (6). Ten SLC26 family members have been identified in humans, several of which are associated with inherited or acquired disorders (7). Among these, Prestin (SLC26A5) is notable for its specialized motor activity in auditory sensory cells, where it contributes to cochlear amplification and hearing (7–10). Genetic alterations in SLC26 family members have also been linked to a range of pathological conditions, underscoring the physiological importance of this transporter family.

Structural determinations of SLC26 transporters provide insights into substrate recognition, conformational transitions, and mechanisms of transport regulation (11, 12). These proteins assemble as dimers with each protomer adopting a characteristic architecture comprising 14 transmembrane helices organized into two structurally related bundles of seven helices (7+7 arrangement) with a pseudo two-fold symmetry between them. The dimeric architecture is important for transporter function as mutations that disrupt interprotomer interactions or destabilize dimer formation can impair anion transport (12). Each protomer comprises three principal structural elements: the core domain, the gate domain, and the cytoplasmic sulfate transporter and anti-sigma factor antagonist (STAS) domain, which collectively contribute to substrate translocation and regulation (6).

The core domain forms the central transport machinery and comprises transmembrane helices TM1–TM4 and TM8–TM11. These helices create the substrate-binding cavity, where anions interact with residues positioned primarily at the interface of TM3 and TM10. The chemical and electrostatic properties of this binding pocket contribute to substrate recognition and selectivity (12–15). The gate domain, comprising TM5–TM7, lies adjacent to the core domain and provides a relatively stationary scaffold during transport. Substrate translocation is achieved through movements of the core domain relative to the gate domain, involving elevator-like displacement coupled with rotational rearrangements. These coordinated motions facilitate alternating access to the substrate-binding site across the lipid bilayer (16).

The cytoplasmic STAS domain represents an additional regulatory element that distinguishes SLC26 transporters from several other anion transporter families including SLC4 and SLC23 (17–22). In SLC26 transporters, STAS domains frequently participate in interprotomer interactions through domain-swapped arrangements that contribute to dimer stability and regulation of transport activity. The STAS domain has also been implicated in intracellular trafficking and interactions with cytoskeletal and signaling proteins, including IQGAP1, a GTPase-activating scaffold protein reported to modulate anion exchange activity (23). Structurally, the STAS domain comprises a mixed α-helical and β-sheet architecture and contributes to the cytoplasmic interface of the transporter dimer (24). In many SLC26 proteins, it is connected to the transmembrane region through a linker associated with TMH14. Beyond its structural role, the STAS domain influences the conformational dynamics of the core and gate domains, thereby modulating transport activity. Removal of the STAS domain has been shown to compromise transporter function, emphasizing its contribution to the structural integrity and regulatory mechanisms of SLC26 proteins (12, 16).

To elucidate the molecular mechanisms underlying sulfate transport and its regulation, we determined two high-resolution structures of the sulfate transporter SiSulT: an apo, inward-facing state at 2.96 Å resolution and a sulfate-bound, occluded state at 2.44 Å resolution. Site-directed mutagenesis combined with transport assays was used to assess the functional contributions of sulfate-interacting residues, confirming their importance for transport. Further structural comparison of the two states provides insights into the molecular basis of sulfate import and its regulation by the cytoplasmic STAS domain.

## Results

### Overall structure of SiSulT

Full-length SiSulT from *S. indica* was expressed in *S. cerevisiae* with an N-terminal FLAG tag and a C-terminal 10×His tag. The protein was purified from the membrane fraction using lauryl maltose neopentyl glycol (LMNG) supplemented with cholesteryl hemisuccinate (CHS) in 50 mM Tris and 300 mM NaCl at pH 7.5 (Methods and *SI Appendix*, Fig. S1). The cryo-EM structure of apo-SiSulT was determined at an overall resolution of 2.96 Å (*SI Appendix*, Fig. S2). The reconstructed density revealed a homodimeric assembly in which the two protomers each adopt an inward-open conformation within the LMNG/CHS micelle (Fig. 1A).

**Figure 1.**
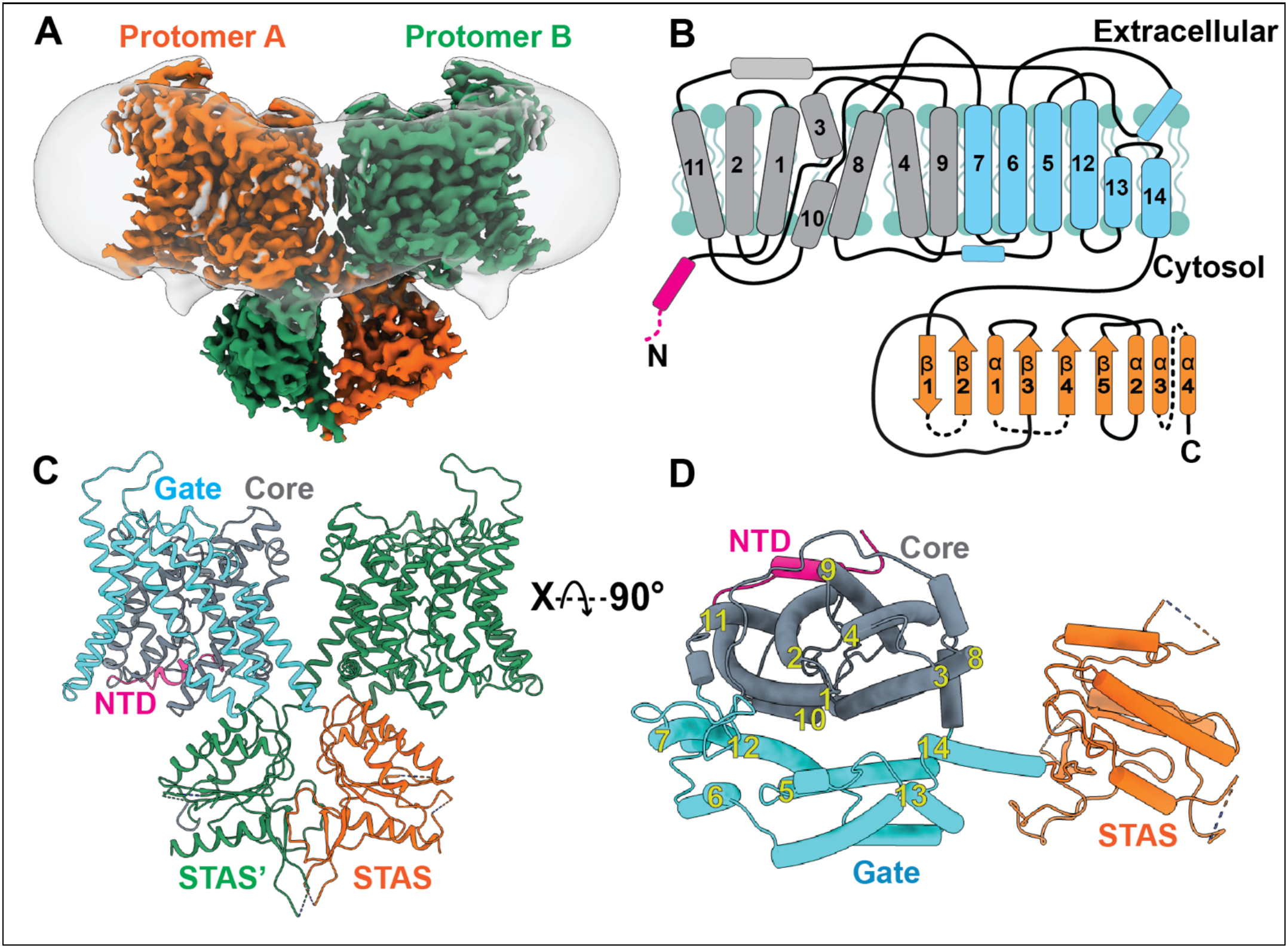
Cryo-EM structure and domain architecture of SiSulT. **(A)** Cryo-EM density map of the homodimer apo-SiSulT in an LMNG/CHS detergent micelle at 2.96 Å resolution. Protomer-A is shown (in orange) and protomer B (green). **(B)** Topology diagram illustrating the transmembrane helices (TMHs 1–14), with the N- and C-termini and extracellular and cytosolic sides indicated. **(C)** Structural arrangement of the two protomers, the N-terminal domain (NTD) of protomer A is pink, central core (gray), gate (cyan), and STAS (orange) domains. The protomer B is shown in green. **(D)** Protomer A top view of the structural organization of the NTD, core, gate, and STAS domain, highlighting the relative arrangement of these elements and the numbered TMHs.

Each protomer contains a membrane-embedded region comprising 14 TMHs, followed by a cytosolic STAS (sulfate transporter and anti-sigma factor antagonist) domain (Fig. 1B-C and *SI Appendix*, Fig. S3). The two protomers exhibit a domain-swapped arrangement of their C-terminal STAS domains (Fig. 1C). The transmembrane region displays the characteristic structural organization of the SLC26 transporter family, with two sets of seven helices exhibiting an approximate pseudo-twofold relationship (TM1–TM7 and TM8–TM14), consistent with the architecture reported for other members of the SLC26, SLC4, and SLC23 transporter families (12, 14, 15, 25–28).

Based on their structural organization, the 14 TMHs can be subdivided into a central core domain, formed by TM1–TM4 and TM8–TM11, and a surrounding gate domain, comprising TM5–TM7 and TM12–TM14 (Fig. 1C-D). The N-terminal domain (NTD) and C-terminal STAS domain represent additional structural elements associated with the transmembrane region. Notably, TM3 and TM10 adopt partially unwound, extended conformations and converge near the center of the membrane. Together with TM1 and TM8, these helices delineate a central cavity within the core domain (Fig. 1D).

The TMHs of both protomers make a V shaped cavity between them (*SI Appendix*, Fig. S4). TM14 crossover between the protomers make the end of the V shaped cavity where L480, L483, L484 and V487 of each protomer form a hydrophobic interaction network (*SI Appendix*, Fig. S4C-D). The upper regions of TMHs are not in direct interaction with lipidic densities between protomers (*SI Appendix*, Fig. S4 A-B). The cytosolic regulatory STAS domain of one protomer makes a large interface interaction area (2246.5 Å^2^) with the transmembrane domains and intracellular loops of the other protomer.

### Molecular basis of sulfate recognition in SiSulT

To understand how the transporter binds sulfate, we incubated SiSulT with 100 mM Na_2_SO_4_ for 10 min on ice before preparing cryo-EM grids. The sulfate bound SiSulT structure was determined to an overall resolution of 2.44 Å (*SI Appendix*, Fig. S5-S6). The structure is a parallel homodimer of monomers, each in an inward-facing occluded conformation. The cryo-EM map shows strong extra non-protein density in the transmembrane domain region at the interface between TM3 and TM10 that was not present in the apo structure. Based on its size, shape, and position within the cavity, this density is consistent with a sulfate ion (SO_4_^2-^) bound near the N-terminal ends of TM3 and TM10. The cavity is strongly basic with a patch of positive potential that harbors the doubly negative SO_4_^2-^ ion (Fig. 2C, left).

**Figure 2.**
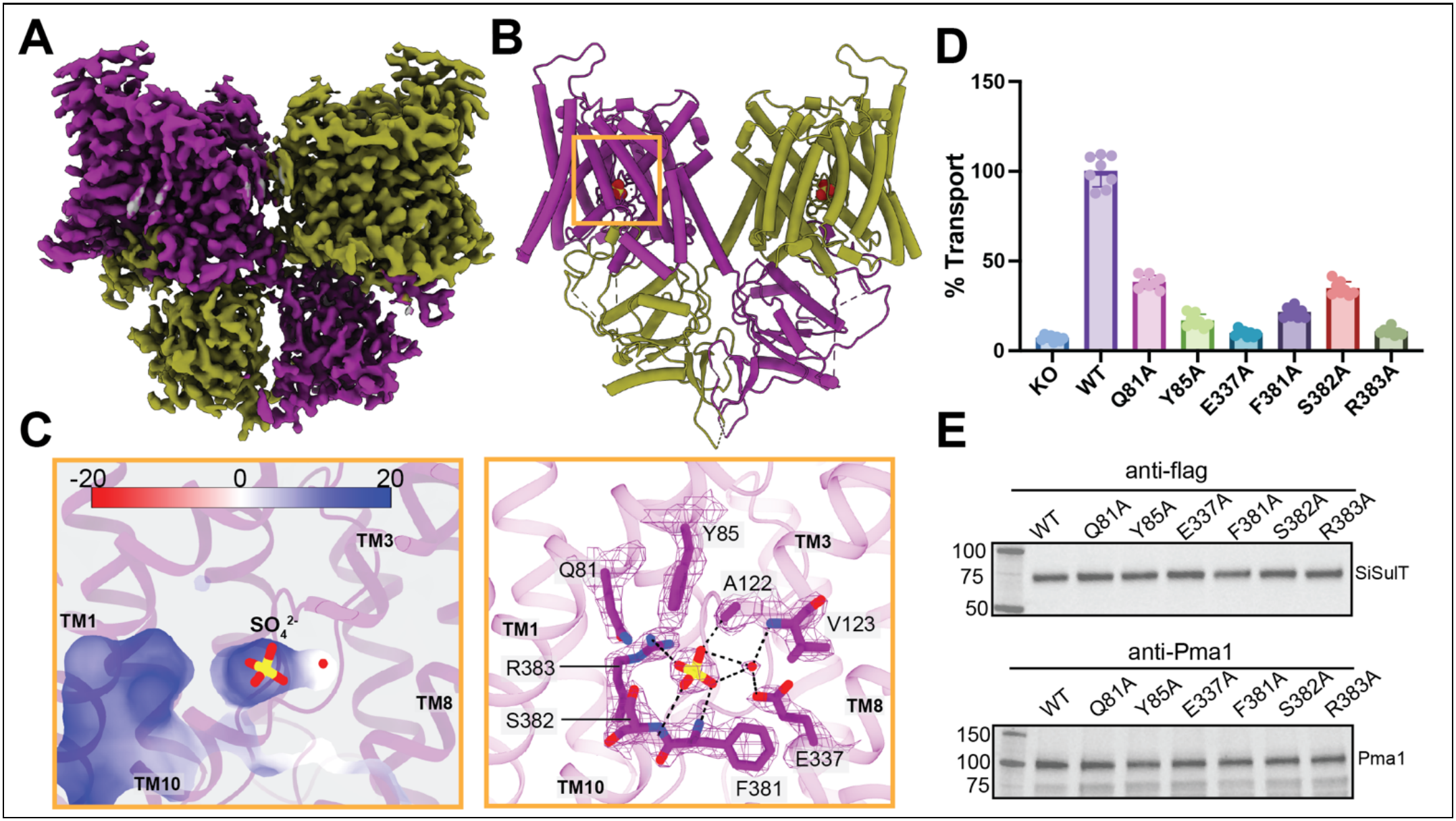
Structural basis for sulfate binding in SiSulT. **(A)** Cryo-EM density map of the dimeric SiSulT transporter viewed parallel to the membrane plane. Individual protomers are shown in magenta and olive. **(B)** Cartoon representation of the SiSulT dimer. The boxed region highlights the sulfate-binding pocket located at the interface of TMHs, with bound sulfate ions shown as red spheres. **(C)** Close-up views of the sulfate-binding site. Left, electrostatic surface representation of the binding pocket colored according to electrostatic potential (−20 to +20 kT/e), illustrating a positively charged pocket surrounding the sulfate. Right, detailed interactions between sulfate and residues lining the binding site. Residues Q81, Y85, A122, V123, E337, F381, S382, and R383 are shown as sticks, and hydrogen bonds are indicated by dashed lines. **(D)** Quantification of transport activity for WT and mutant transporters, expressed as a percentage of WT activity. KO indicates the transporter-knockout strain. Data are presented as mean ± SD and individual measurements are shown as open circles. **(E)** Western blot analysis of wild-type (WT) and mutant transporter expression using anti-flag (top) and anti-Pma1 (bottom) antibodies to assess protein expression and plasma membrane (PM) localization. Pma1 serves as a loading and PM fraction control.

The sulfate ion is coordinated by six residues from the core domain: Q81 (TM1), Y85 (TM1), A122 (TM3), F381 (TM10), S382 (TM10), and R383 (TM10). These residues are positioned within hydrogen-bonding distance of the bound sulfate ion (Fig. 2C, right). An additional well-defined density, located approximately 3.1 Å from the sulfate ion, was assigned as a water molecule. This water molecule forms hydrogen-bonding interactions with the sulfate ion and is stabilized through interactions with the side chain of E337 (TM8) and the backbone amide of V123 (TM3). Together, these interactions define the local hydrogen-bonding network surrounding the sulfate-binding site (Fig. 2C, left). This position is more accessible from the intracellular side placing SiSulT in an inward-facing occluded state (Fig. 2A-C).

To assay sulfate transport, we used a double-knockout strain of yeast (*S. cerevisiae* HK14) with the high-affinity sulfate transporters Sul1 and Sul2 knocked out. We complemented its sulfate transport function by expressing SiSulT in this strain as reported earlier (2). As expected, expression of WT SiSulT complements the function and showed SiSulT-dependent sulfate accumulation in the yeast strain (Fig. 2D). We then tested the contribution of residues determined from the structure to interact with the substrate sulfate ion (Q81, Y85, F381, S382 and R383) that directly interact with sulfate ion, and E337 (a possible site that could be involved in proton transport) by mutating them into alanine and assaying sulfate uptake in comparison to the WT SiSulT expressing strain. In comparison to WT, all variants show significantly reduced transport (Fig. 2D). Variants of two residues, R383 directly involved in interaction with sulfate ion with two H-bonds, and E337 a possible proton transport site show maximum around 80% loss in transport function.

We confirm that the loss in function in these mutants is not due to reduced expression on the plasma membrane by probing the WT and mutants’ plasma membrane fraction with anti-flag antibody for SiSulT expression and anti-Pma1 (plasma membrane H^+^-ATPase) antibody for a plasma membrane and loading control. Our data indicate that these mutations didn’t change the expression or localization of SiSulT (Fig. 2E). Loss of uptake can therefore be attributed to the mutations rather than to poor expression or mis-localization.

### Conformational changes associated with sulfate release in SiSulT

To characterize the conformational changes upon sulfate release in SiSulT, we superimposed the sulfate-bound structure with the inward-facing apo structure and calculated the Cα root-mean-square deviation (RMSD) as 0.80 Å. We further examined the distances between equivalent residues across the two protomers to assess changes in dimer organization (Fig. 3A). A prime (′) following a residue number indicates the corresponding residue in the second protomer. At the extracellular-facing side, the distance between G282 and G282′ increases from 95.0 Å in the sulfate-bound state to 97.2 Å in the apo state, indicating a more open dimer conformation in the apo state (Fig. 3A). Similarly, the distance between S325 and S325′ located near the dimer axis, increases more modestly from 11.5 Å to 12.0 Å in the apo state upon sulfate release (Fig. 3A). Together, these changes suggest that sulfate release promotes a more relaxed dimer arrangement in SiSulT.

**Figure 3.**
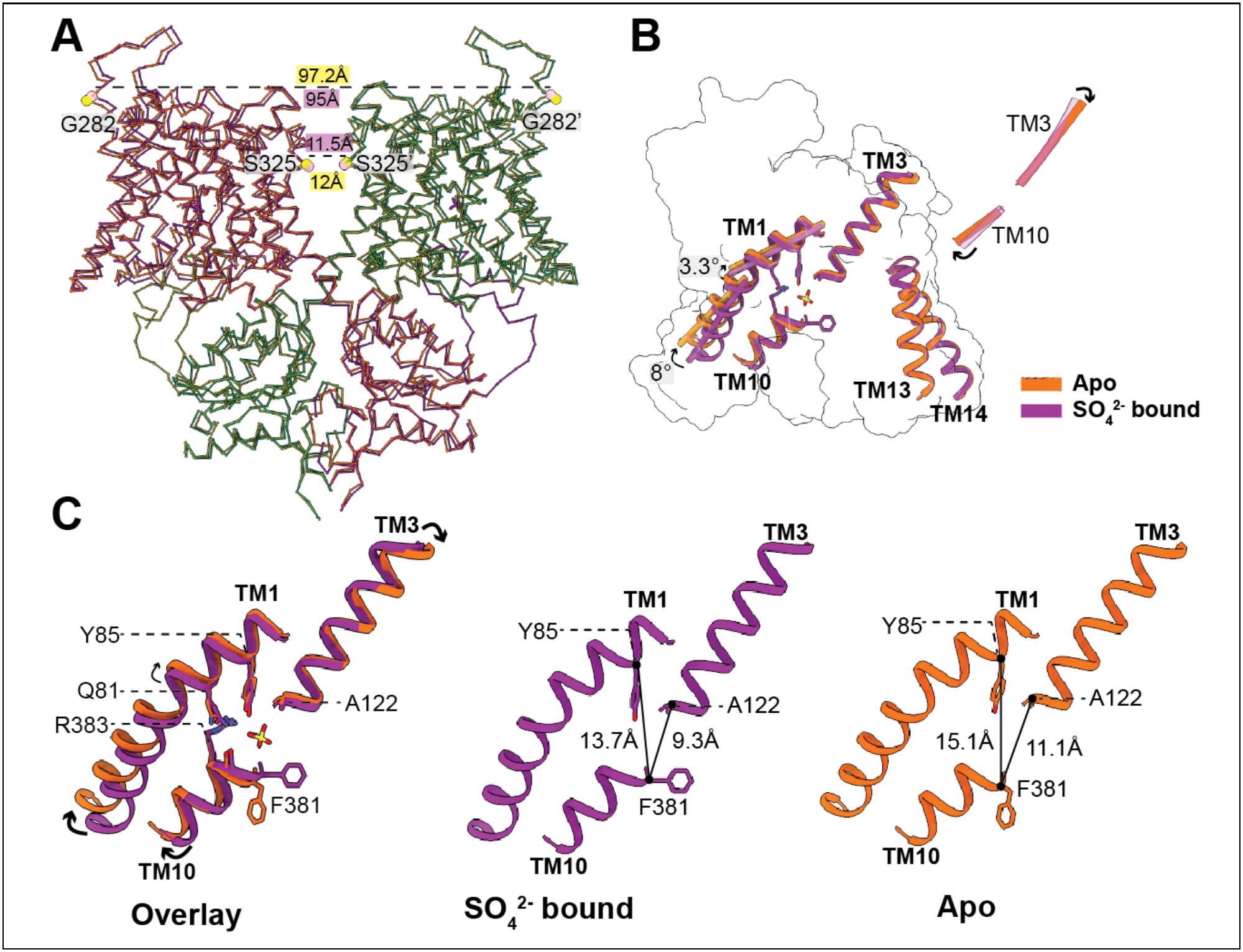
Structural basis of sulfate release in SiSulT. **(A)** Overlay of the apo and sulfate-bound SiSulT dimers, shown as ribbon traces. Apo is color in orange for protomer A and green for protomer B Sulfate bound protomer A color magenta and protomer B color in olive. Distances between the labeled residues (G282/G282′, S325/S325′) are shown in yellow boxes for the apo and pink box for sulfate-bound structure. Apo residue shown as yellow sphere and Sulfate-bound in pink sphere. Primed residues denote the protomer B residues. **(B)** Superposition of the apo (orange) and sulfate bound (magenta) structures using TM13 and 14 as reference, showing the relative displacement of TMHs TM1, TM3 and TM10. Arrows indicate the direction of helix movement upon sulfate release. **(C)** Close-up of the sulfate-binding region TM1/TM3/TM10 helix bundle. The left panel shows the overlay of the apo (orange) and sulfate-bound (magenta) structures, with key residues Y85, Q81, R383, A122 and F381 shown as sticks. The middle and right panels show the sulfate-bound and apo structures, respectively. Black lines indicate the distances between Y85 on TM1 and F381 on TM10 (sulfate-bound, 13.7 Å; apo, 15.1 Å) and between A122 on TM3 and F381 (sulfate-bound, 9.3 Å; apo, 11.1 Å), illustrating helix bundle contraction around the bound sulfate ion.

To identify the regions undergoing the most prominent structural rearrangements, we aligned the sulfate-bound and apo protomer A structures using TM13 and TM14 of the gate domain as reference elements since these helices exhibit minimal positional changes (Fig. 3B). Relative to this reference, substantial conformational rearrangements are seen in TM1, TM3, and TM10 of the core domain, which contribute directly to sulfate coordination (Fig. 2C). In particular, the first and second halves of TM1 tilt by approximately 8° and 3.3°, respectively, away from the sulfate-binding pocket on sulfate release, suggesting a pivoting motion rather than rigid-body displacement. TM3 and TM10 also underwent coordinated downward shifts, although to a lesser extent (Fig. 3B-C). Collectively, these movements result in a more relaxed sulfate-binding pocket upon release. Specifically, the distance between the backbone carbon of F381 (TM10) and Y85 (TM1) increased from 13.7 Å to 15.1 Å, while the distance between F381 and A122 (TM3) increased from 9.3 Å to 11.1 Å upon sulfate release (Fig. 3C). These structural rearrangements reshape the binding pocket as sulfate-coordinating residues move away upon release into the cell.

### STAS domain interactions stabilize the core and gate domains

The STAS domain of one protomer forms an extensive (2246.5 Å^2^) interface with the core and gate domains of the opposing protomer, from the cytoplasmic side of the transporter (Fig. 4A). This is mediated by multiple interdomain contacts, including hydrogen bonds that connect the STAS domain to both domains of the transmembrane region. Within the core-domain interface R347 forms a hydrogen bond with D626′ of the STAS domain. Conservation analysis using ConSurf analysis reveals that both positions are evolutionarily conserved among SLC26 family members from diverse species (Fig. 4B).

**Figure 4.**
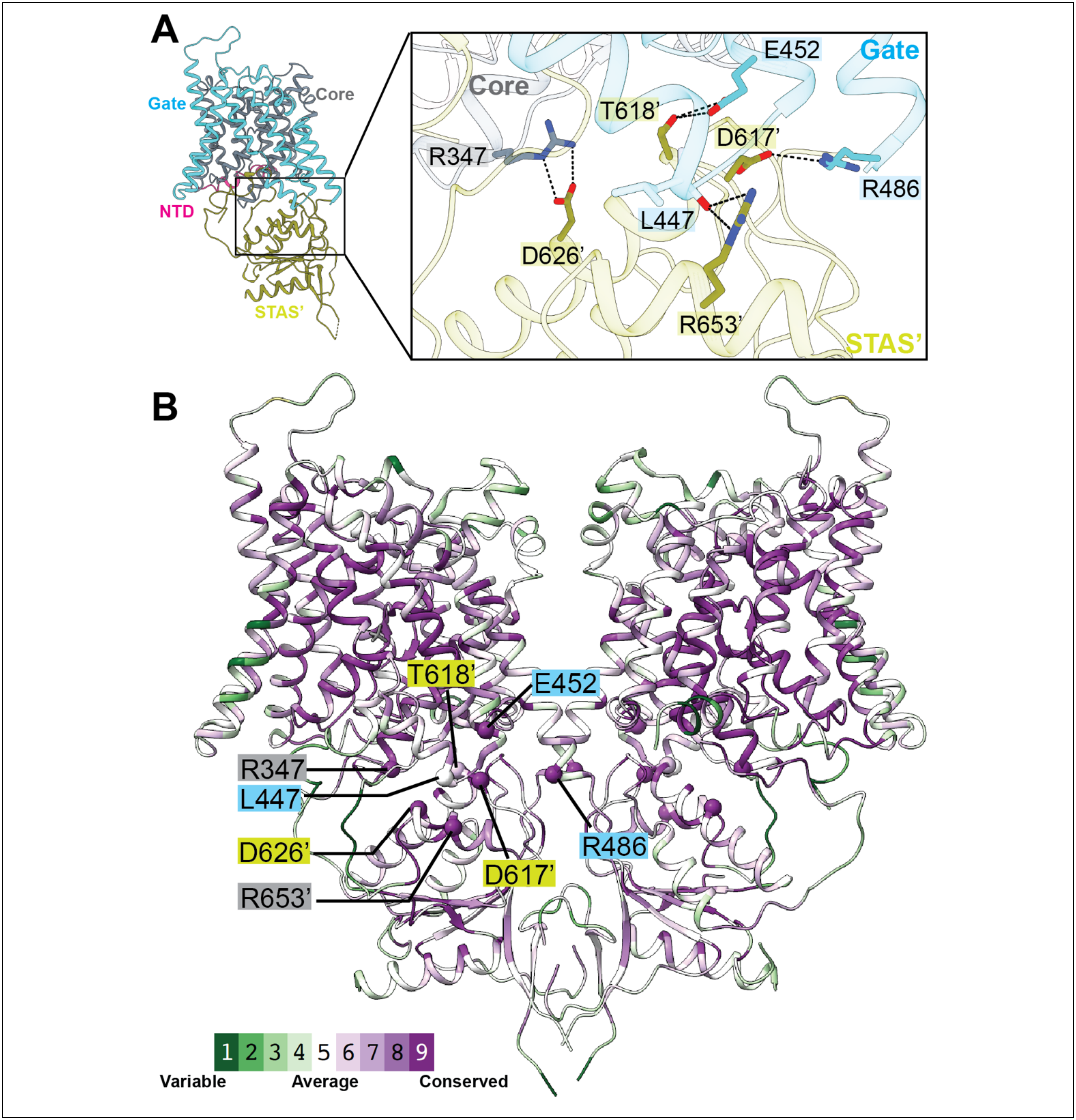
Interactions at the interface between the STAS domain and the transmembrane domains (TMDs). **(A)** Structural model of the transporter, with the Core domain (gray), Gate domain (cyan), N-terminal domain (NTD, pink), and the cytoplasmic STAS domain (olive) colored as labeled. The boxed region is enlarged at right to show the interface interaction of STAS with the core and gate domains. Hydrogen bonds are shown as dotted lines. Key residues in the STAS domain are labelled in olive, gate domain in cyan and core domain in gray box. **(B)** Sequence conservation analysis of SiSulT orthologs using ConSurf (29). Residues are colored according to their degree of evolutionary conservation, with purple representing the most conserved positions and green indicating the least conserved. Spheres mark the residues highlighted in panel A. Gate domain residues are shown in cyan, core domain residues in gray, and the cytoplasmic STAS domain is outlined by an olive-colored box.

The gate-domain interface is stabilized by three additional interactions. R486, E452, and L447 form hydrogen-bonding contacts with D617′, T618′, and R653′ of the STAS domain, respectively. The residue D617′ and its interacting partner R486 both show high evolutionary conservation in orthologs (Fig. 4B). The second interaction involves E452 of the gate domain and T618′ of the STAS domain. Although the position corresponding to E452 is highly conserved, however conservation of its interacting partner T618′ is more variable (Fig. 4B). Finally, R653′ forms a hydrogen bond with the backbone oxygen of L447. Because this interaction involves the backbone rather than the side chain of L447, the residue itself is least conserved across the transporters examined (Fig. 4B). Collectively, these findings indicate that the STAS–TMD interface is maintained through a combination of conserved electrostatic interactions and structurally adaptable contacts. These interdomain interactions may contribute to stabilizing the relative positioning of the core and gate domains, thereby helping maintain the overall structural organization of the transporter.

### STAS domain loops mediate extensive interprotomer interactions with the transmembrane domains

The sulfate-bound SiSulT structure revealed additional density extending from the STAS domain toward the cytoplasmic side where it contacts the TMDs. The quality of this density was sufficient to trace and assign the corresponding amino acid sequence (*SI Appendix*, Fig. S6). We identified two distinct loop regions: a longer loop comprising residues 665–690 (Fig. 5A–C) and a shorter loop comprising residues 568–579 (Fig. 5D–F). Electrostatic surface representation revealed that this loop is positioned against a predominantly positively charged surface of the neighboring protomer (Fig. 5A and D). Consistent with this arrangement, the loop is enriched in acidic residues, which facilitate electrostatic interactions with positively charged residues on the core and gate domains.

**Figure 5:**
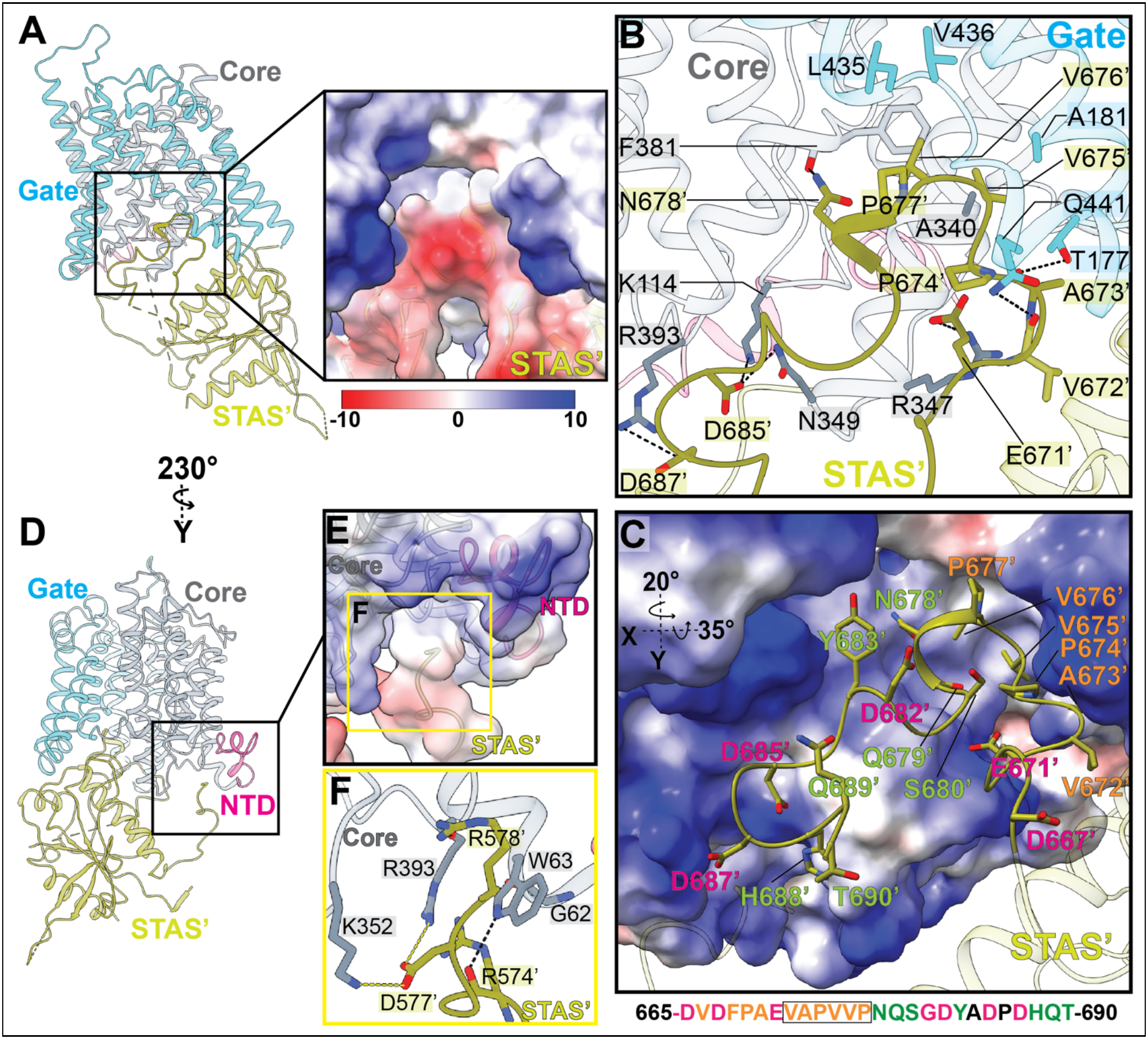
Interprotomer contacts between the STAS domain loops with the core and gate domains of SiSulT. **(A)** Cartoon representation of SiSulT, with the NTD (pink), core (gray), gate (cyan) domains of protomer A and STAS (olive) domain of protomer B. The inset shows the electrostatic surface potential of the boxed region, with the STAS domain loop from the neighboring protomer. Surface potentials are colored from −10 (red) to +10 (blue) [kT/e] as calculated in ChimeraX. **(B)** Close-up of box region in A showing the interaction between the loop of the STAS’ domain (olive) and the core and gate domains. Interacting residues are shown as sticks, dashed lines indicate hydrogen bonds. Primed residue numbers denote the neighboring protomer STAS domain. **(C)** The large loop segment of the STAS’ domain (residues 665-690) shown on the electrostatic surface of the adjacent subunit, rotated by 20° about X and 35° about Y relative to panel B. Acidic residues are labeled in pink, polar residue in green, nonpolar in orange. The sequence of the segment 665 to 690 is shown below with similar color code. **(D)** SiSulT viewed after a 230° rotation about the Y axis relative to panel A showing small loop of the STAS’ domain position between NTD and core domain. The boxed region is enlarged in panel E. **(E)** Electrostatic surface potential of the NTD, core and STAS’ domain loop interface, colored as in panel A. **(F)** Close-up of the contacts between the core domain and small loop of STAS’ domain. Interacting residues are shown as sticks. Hydrogen bonds in black and salt bridges between residues in yellow dashed line.

The longer loop contains negatively charged residues (D667′, E671′, D682′, D685′, and D687′) at both ends, flanking a central hydrophobic stretch (-VAPVVP-), and engages the TMDs through both electrostatic and hydrophobic interactions (Fig. 5C). Both ends of the loop are further stabilized by a network of hydrogen-bonding interactions. At one end, E671′ forms a hydrogen bond with core domain residue R347, while the backbone oxygen atoms of V672′ and A673′ interact with gate domain residues Q441 and T177, respectively. At the other end, D687′ forms a hydrogen bond with core domain residue R393, D685′ interacts with K114 and N349, and N678′ forms a hydrogen bond with the backbone oxygen of F381 (Fig. 5B). The central hydrophobic stretch -VAPVVP- of the loop makes hydrophobic interactions with surrounding hydrophobic residues F381, L435, V436, A181, A340 of the TMDs.

The shorter loop (568–579) present between core and N-terminal domain (NTD). Negatively charge D577’ residue’s side chain of short loop present near core domain positively charged residues K352 and R393 at 5.1 Å and 6.5 Å respectively (Fig. 5D). This opposite charge contributes the electrostatic interaction. This loop is further stabilized by multiple hydrogen bonds between the carbonyl of R574’ and the N-H of W63, and between the N-H of R578’ and the carbonyl of G62 (Fig. 5D-F). These interactions provide additional structural connections between the STAS and transmembrane domains and contribute to stabilizing the dimeric architecture of SiSulT.

## Discussion

Our structural analyses suggest that SiSulT mediates sulfate transport through an elevator-like mechanism involving coordinated movement of the core and gate domains, accompanied by dynamic rearrangements of TM3, TM10, and the STAS domain (Fig. 6). In elevator-type transporters, substrate translocation is achieved through the movement of a substrate-binding domain relative to a relatively stationary scaffold domain, allowing the substrate-binding site to alternately access portals on the extracellular and intracellular sides of the membrane (30–32). The observed structural rearrangements of TM3 and TM10 in representative SLC transporter homologues during transitions between outward-facing and inward-facing states provide a framework for proposing a similar transport mechanism for SiSulT (Fig. 6A).

**Figure 6.**
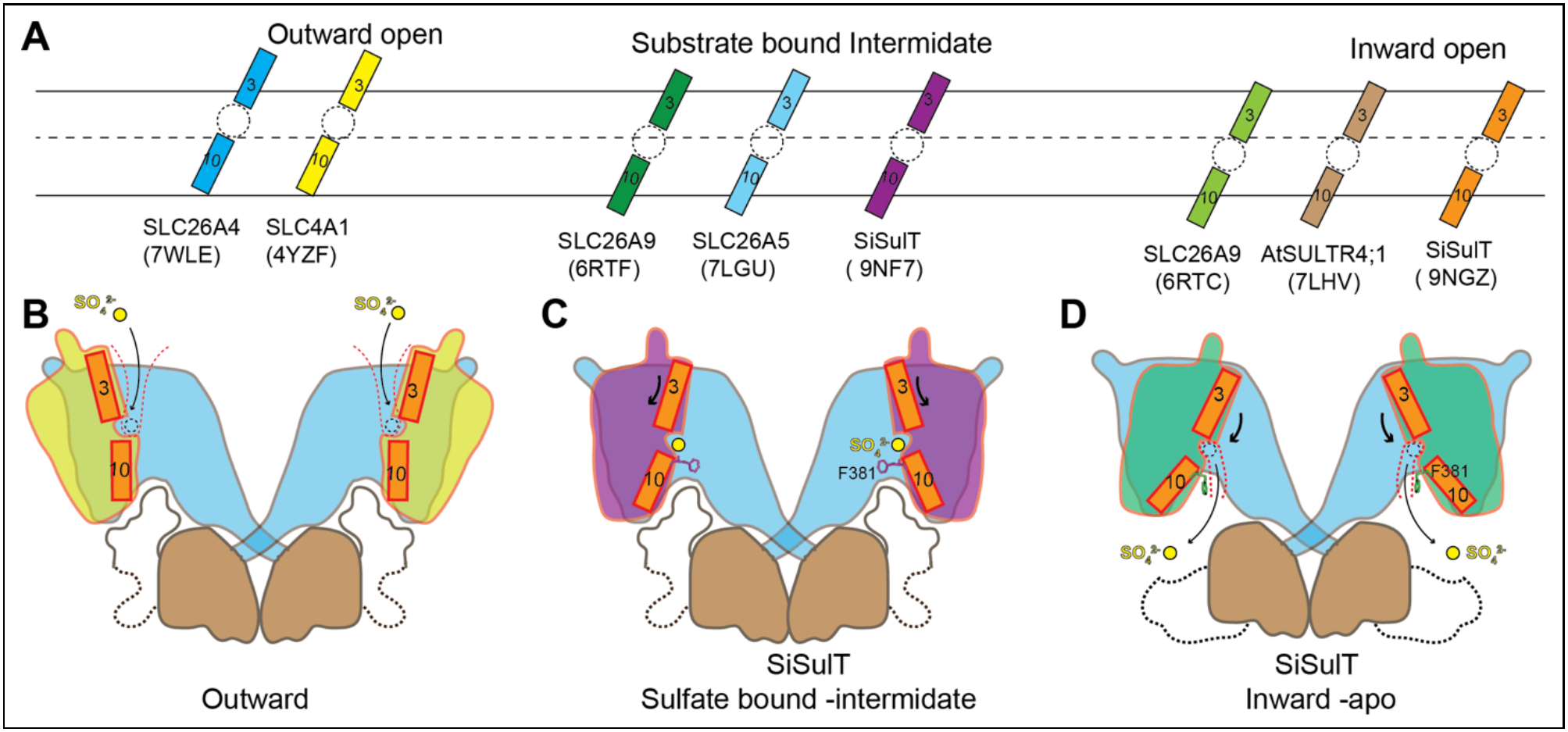
Proposed model of SO_4_^2-^ import by SiSulT. **(A)** Positions of TM3 and TM10 relative to the plasma membrane in representative SLC homologues are captured in different conformational states (12, 16, 25, 33, 34). TM3 and TM10 shift downward on transition from the outward-facing to the inward-facing state. The dashed circle marks the substrate-binding site. **(B–D)** Proposed elevator mechanism of SO_4_^2-^ import by SiSulT, showing accessibility of binding site in the TMDs from outward-open to inward-open. **(B)** Hypothetical outward-open model of SiSulT, based on outward-open structures of representative SLC homologues [SLC26A4, PDB 7WLE (16); SLC4A1, PDB 4YZF (33)]. The gate domain is shown in light blue and the core domain in light lemon; the sulfate-binding site between TM3 and TM10 is indicated by a black dashed circle. The red dashed line indicates the opening of the binding site to the extracellular side. **(C)** Sulfate-bound occluded intermediate structure of SiSulT. The core domain is shown in magenta, and the yellow circle marks the sulfate ion bound between TM3 and TM10, where it interacts with the backbone of F381 in TM10. In this state, the STAS domain loop contacts both the core and gate domains and acts as a cytoplasmic gate, preventing sulfate from accessing the binding site from the cytoplasm (i.e., blocking reverse transport). **(D)** Inward-open apo structure of SiSulT. Further downward movement of TM3 and TM10 disrupts the F381–sulfate interaction, and the F381 side chain flips toward the lower cavity. The resulting steric clash with the STAS’ domain displaces the loop, opening the cavity to the cytoplasm and allowing release of the sulfate ion into the cytosol.

Based on structural comparisons with outward-open conformations of representative SLC homologues (16, 33), we propose a hypothetical outward-open state of SiSulT in which the sulfate-binding site, located between TM3 and TM10, is accessible from the extracellular side (Fig. 6B). In this proposed conformation, the core domain may undergo rearrangements relative to the gate domain to expose the substrate-binding cavity to the extracellular environment, facilitating sulfate binding. Following substrate binding, SiSulT may undergo a conformational transition toward an intermediate state, trapping sulfate within the binding site. Our sulfate-bound structure of SiSulT represents a potential intermediate in this transport cycle, in which sulfate is coordinated within the transmembrane core between TM3 and TM10, including an interaction with the backbone of F381 in TM10 (Fig. 6C).

E337 is conserved among plant and fungal species and has been implicated in proton cotransport, based on E/Q mutation in the *Arabidopsis thaliana* homolog AtSULTR4 that removes the pH dependence of transport (12). Its conservation among Na^+^ driven transporters of the SLC26 family in mammals may indicate a role there in facilitating Na^+^ cotransport (12).

Being an endophytic fungus *S. indica* facilitates sulfate acquisition from the soil and supplies it to colonized plant (2). An important feature that distinguishes the SiSulT from its plant homologue sulfate transporter AtSULTR4;1 is presence of extra flexible loop region in STAS domain (*SI Appendix*, Fig. S7). Although all SLC26 members possess the STAS domain but only few have extra loop domain (*SI Appendix*, Fig. S7). For example, SLC26A9 protein contains the STAS domain loop. The cryo-EM structure of mouse SLC26A9 was determined using a truncated construct in which the intervening loop within the STAS domain was removed (25). In contrast, the structure of human SLC26A9 was resolved using the full-length protein, although the intervening loop within the STAS domain remained unresolved due to its intrinsic disorder (26). In our sulfate bound SiSulT structure density reveals a partial loop (25 amino acids) of the STAS domain stabilized by interactions with core and gate domain residues.

Although a clear role of the STAS domain is not known, earlier studies have shown that deletion of the STAS domain negatively impacts the transporters’ function (12, 17). Based on previous studies multifaceted mechanisms have been proposed for a STAS domain regulatory role. Since the STAS domain makes multiple interaction with core and gate domains of the other protomer, the deletion of the STAS domain impacts protein stability and dimerization (12). In plants the role of the STAS domain has been proposed as a docking site for other regulatory proteins. For example, in *Arabidopsis*, the STAS domain of the sulfate transporter SULTR1;2 binds O-acetylserine(thiol)lyase (OASTL/cysteine synthase). Importantly, this interaction depends on intracellular sulfur-metabolism conditions. O-acetylserine (OAS) promotes the interaction, whereas sulfide antagonizes it. Binding of OASTL to the STAS domain reduces sulfate transport, while STAS binding increases OASTL activity. The implication is that the STAS domain is a feedback loop that senses whether the downstream sulfur-assimilation machinery is in a metabolic state capable of handling incoming sulfate (35). STAS domains are evolutionarily related to bacterial anti-sigma-factor antagonist proteins such as SpoIIAA, where phosphorylation/ dephosphorylation of a conserved Ser is a bona fide regulatory switch. Intriguingly, the equivalent potential phospho-acceptor is conserved in *A. thaliana* SULTR1;2 as Thr587. Mutating that residue strongly compromises sulfate transport. This led to the proposal that phosphorylation of the transporter STAS domain might regulate activity (20).

Our sulfate-bound intermediate structure shows the interaction of the STAS’ domain loop with both the core and gate domains. These interdomain contacts suggest that the STAS’ domain loop contributes to stabilizing the occluded state while restricting access of the substrate-binding cavity to the cytoplasmic side. We propose that this loop functions as a cytoplasmic gate, preventing premature sulfate release and potentially restricting reverse access of sulfate from the cytoplasm. The extensive interactions between the STAS domain loop and the TMDs may therefore contribute to coupling conformational transitions in the transporter to substrate translocation, beyond its previously proposed role in structural stabilization. Recently in human phosphate transporter XPR1 (SLC53A1) a similar loop-based regulation from an intracellular SPX domain of phosphate transport has been proposed (36).

Transition toward the inward-open state involves further downward movement of TM3 and TM10, consistent with the elevator-like movement observed in representative SLC transporters (Fig. 6A and D). This rearrangement disrupts the interaction between the backbone of F381 and the bound sulfate ion, facilitating sulfate release into the cytoplasm. Concurrently, repositioning of the F381 side chain toward the lower cavity generates a steric clash with the STAS domain loop, destabilizing its contacts with the core and gate domains. Displacement of this loop would subsequently expose the substrate-binding cavity to the cytoplasmic side, facilitating sulfate release (Fig. 6D). Thus, the movement of TM3 and TM10 may be coupled to remodeling of the STAS domain loop, providing a coordinated mechanism for substrate release and cytoplasmic cavity opening.

Collectively our structural observations support a model in which SiSulT undergoes alternating access through elevator-like movement of the core domain relative to the gate domain, coupled to dynamic regulation by the STAS domain loop. The STAS domain loop may serve as a cytoplasmic gate that stabilizes the intermediate state and is displaced during the transition to the inward-open conformation, thereby facilitating sulfate release. This model provides a mechanistic framework for understanding how the transmembrane domain movements and STAS-associated regulatory elements cooperate to mediate sulfate transport in *S. indica*.

## Materials and Methods

### Cloning, expression, and purification

The gene encoding the *S. indica* sulfate transporter SiSulT (UniProt: A0A2R4FYB8) was commercially synthesized by GenScript and cloned into the yeast expression vector p423_GAL1 (37). The construct was designed to carry an N-terminal FLAG tag (DYKDDDDK) followed by a 3C protease recognition site, and a C-terminal thrombin cleavage site followed by a 10xHis tag. Genes encoding sulfate-binding-site mutants were by GenScript.

For expression, *S. cerevisiae* DSY-5 (*MATa leu2 trp1 ura3-52 his3 pep4 prb1*) were transformed with the designed expression construct. Transformants were cultured in histidine-deficient synthetic dropout medium (SD–His) for 24 h, followed by induction with 4xYPG medium at a final concentration of 1×YPG for 16 h. Cells were collected after induction and cell pellets were resuspended in yeast lysis buffer (50 mM Tris pH 8.0, 500 mM NaCl, at 4°C) supplemented with one tablet of EDTA-free protease inhibitor cocktail (cOmplete, Roche). Cell disruption was performed using a bead beater with 0.5-mm glass beads for 10 cycles, each consisting of 1 min of disruption followed by 5 min of pause for cooling. The resulting lysate was passed through filter paper under vacuum to remove the glass beads and unbroken cells. The filtrate was subsequently subjected to ultracentrifugation at 40,000 rpm for 150 min. The resulting membrane pellet was either stored at −80°C or used immediately for solubilization.

For membrane solubilization, 8 g of membrane pellet was resuspended in 120 mL of solubilization buffer containing 50 mM Tris pH 7.5, 300 mM NaCl, 0.5% (w/v) LMNG, 0.05% (w/v) CHS, and one protease inhibitor tablet. The suspension was gently stirred for overnight at 4°C, followed by centrifugation at 30,000 rpm for 30 min at 4°C to remove insoluble material. The supernatant was collected, passed through a 0.45-µm filter, and supplemented with imidazole to a final concentration of 6.5 mM. The filtered sample was loaded onto 2 mL of pre-equilibrated cobalt-affinity resin (TALON). Binding was allowed to proceed for 3 h, at 4°C with gentle mixing. The flow-through was collected, and the resin was washed with 50 mL of Buffer A (50 mM Tris, 300 mM NaCl, 0.01% LMNG, and 0.001% CHS, pH 7.5, at 4°C). Subsequently, the resin was sequentially washed with 50 mL each of Wash Buffer 1 and Wash Buffer 2, containing 6.5 mM and 10 mM imidazole, respectively. Bound protein was recovered using 15 mL of elution buffer containing 50 mM Tris, 300 mM NaCl, 0.01% LMNG, 0.001% CHS, and 200 mM imidazole (pH 7.5, at 4°C).

The TALON-purified eluate was buffer exchange to remove the imidazole and subsequently incubated with 2 mL of anti-DYKDDDDK G1 affinity resin (GenScript) for overnight at 4°C. Following incubation, the flow-through was collected, and the resin was washed with 50 mL of Buffer A (50 mM Tris, 300 mM NaCl, 0.01% LMNG, and 0.001% CHS, pH 7.5, at 4°C). FLAG-tagged protein was then recovered using Buffer B (50 mM Tris, 300 mM NaCl, 0.01% LMNG, 0.001% CHS, and 0.25 mg/mL FLAG peptide, pH 7.5, at 4°C).

The affinity-purified protein was concentrated to approximately 1 mL using a 100-kDa molecular-weight-cutoff centrifugal concentrator (Amicon, Millipore). The concentrated sample was subjected to size-exclusion chromatography using a Superose 6 Increase 10/300 GL column pre-equilibrated with buffer A to obtain the purified protein.

### Transport assay

Sulfate transport was measured in the *S. cerevisiae* HK14 strain (38), which lacks the high-affinity sulfate transporters Sul1 and Sul2. HK14 cells were transformed with the p423_GAL1 backbone alone (negative control) or with p423_GAL1 carrying the ORF for wild-type SiSulT or one of the mutants (Q81A, Y85A, E337A, F381A, S382A, or R383A). Transformants were grown for 24 h at 30 °C and 200 rpm in YNB medium lacking histidine and containing 2% glucose. Exponentially growing cells were harvested by centrifugation, washed with sterile PBS, and transferred to sulfur-starvation medium (38) containing 2% galactose to induce SiSulT expression. Cultures were incubated for a further 48 h at 30 °C and 220 rpm, after which the cells were collected and resuspended in fresh MES buffer (pH 5.5).

A 100 mM stock of unlabeled Na_2_SO_4_ was prepared. A 500 µM working solution was made by mixing 4.99 µL of this stock with 1 µL of radiolabeled Na_2_SO_4_ (American Radiolabeled Chemicals, Inc., USA) and bringing the volume to 1 mL with MES buffer (pH 5.5). Uptake assays were initiated by incubating 1 mL of cell suspension (OD_600_ = 1) with sulfate at a final concentration of 100 µM for 45 min at 30 °C. Uptake was terminated by adding 1 mL of ice-cold PBS (pH 7.5), and the cells were washed three times with 1 mL of ice-cold PBS by centrifugation at 5,000 × g for 5 min at 4 °C. After the final wash, equal numbers of cells (normalized by OD) were resuspended in liquid scintillation cocktail at a 1:1 ratio. Cell-associated radioactivity was measured with a MicroBeta 2 microplate scintillation counter (PerkinElmer/Revvity, USA). Experiments were performed with two biological replicates, each with four technical replicates.

### Western blot analysis

The expression and plasma membrane localization of wild-type and mutant SiSulT were compared by western blotting with an anti-FLAG antibody. Membrane fractions from the WT and mutant strains were solubilized in buffer containing LMNG, and protein concentrations were determined with a bicinchoninic acid (BCA) assay. For each strain, 30 µg of solubilized membrane protein was loaded onto two gels run in parallel. After transfer to PVDF membranes, one membrane was probed with an HRP-conjugated anti-FLAG antibody (Sigma-Aldrich, A8592) to detect SiSulT, and the other was probed with an anti-Pma1 antibody (Thermo Fisher Scientific, MA1-91567). Pma1, the plasma membrane H^+^-ATPase, served as both a plasma membrane marker and a loading control. Blots were developed with Clarity Max Western ECL substrate (Bio-Rad) and imaged on a ChemiDoc MP imaging system (Bio-Rad).

### Cryo-EM sample preparation

For apo sample 3 μL of purified SiSulT in 50 mM Tris, 300 mM NaCl, 0.01% LMNG, 0.001% CHS buffer is applied at a concentration of 0.9 mg/mL on Quantifoil Au R1.2/1.3 400 mesh cryo-EM grids. Samples were vitrified by rapid plunging into liquid ethane with an FEI Vitrobot Mark IV, operated at 8 °C and 100% relative humidity, using blot times of range 4–6 s. To prepare the sulfate-bound complex, the protein (0.9 mg/mL) was mixed with 100 mM Na_2_SO_4_ and kept on ice for 10 min prior to grid application. Grids were subsequently vitrified as described for the apo sample.

### Cryo-EM data collection and processing

Data were collected on a Titan Krios electron microscope operated at 300 kV, using SerialEM v4.1 (beta), a total of 6552 movies were acquired for the apo sample and 6392 movies for the sulfate-bound complex on a Gatan K3 detector. Data were collected at a nominal magnification of 105,000× (0.8189 Å/pixel) in non-super-resolution mode, using a defocus range of −1.0 to −2.5 µm. Each movie was fractionated into 80 frames, giving a total electron exposure of ∼47 e^-^/Å².

Movie frames were aligned and motion-corrected with UCSF MotionCor2 (v1.4.1) (39). The corrected micrographs were then processed in cryoSPARC v4.2.1(40), where CTF parameters were estimated by Patch CTF, followed by particle picking, extraction, 2D and 3D classification, and 3D refinement (*see SI Appendix*, Figs. S2 and S5 for the full processing workflows).

### Model building and refinement

An initial model of SiSulT was obtained from the AlphaFold Protein Structure Database (AF-G4T6Y6-F1; https://alphafold.ebi.ac.uk/entry/G4T6Y6) and rigid-body fitted into the cryo-EM map in COOT (41). The model was then improved through iterative cycles of manual rebuilding in COOT and real-space refinement in Phenix (42, 43). Geometric restraints for the sulfate ligand were generated with eLBOW in Phenix. Final model statistics are summarized in *SI Appendix*, Table S1, and structural figures were prepared using UCSF ChimeraX (44, 45).

## Data availability

The structures of apo and sulfate-bound SiSulT are available in the Protein Data Bank under accession codes 9NGZ and 9NF7, with their associated cryo-EM maps in the Electron Microscopy Data Bank under EMD-49397 and EMD-49347, respectively.

## Acknowledgments

Research was supported by National Institute of General Medical Sciences (NIH NIGMS R35GM156263, UC2 HD113474, to R.M.S. P.K. is grateful to IUBMB for the Wood-Whelan Research Fellowship and to the University Grants Commission, Government of India, for providing Junior Research Fellowship and Senior Research Fellowship support. M.G. was supported by National Institute on Aging grant R00AG070271. N.K.K. received funding from the Collins Medical Trust. We are thankful to Johan M. Thevelein, KU Leuven Belgium for providing the HK14 mutant strain used in this study. We thank D. P. Bulkley, G. Gilbert, and M. Harrington for their help with cryo-EM data collection at the UCSF cryo-EM facility, which is funded by NIH grants S10OD020054, S10OD021741, and S10OD026881. AKJ and PK acknowledge the facilities supported by the Department of Biotechnology, Government of India BUILDER grant no. BT/INF/22/SP45382/2022. AKJ is also thankful to Department of Biotechnology, Government of India for providing TATA Innovation fellowship COMP No. 9026.

## References

1. O. P. Narayan, P. Kumar, B. Yadav, M. Dua, A. K. Johri, Sulfur nutrition and its role in plant growth and development. Plant Signal Behav 18, 2030082 (2023).

2. O. P. Narayan, N. Verma, A. Jogawat, M. Dua, A. K. Johri, Sulfur transfer from the endophytic fungus Serendipita indica improves maize growth and requires the sulfate transporter SiSulT. Plant Cell 33, 1268–1285 (2021).

3. D. E. Cole, J. Evrovski, The clinical chemistry of inorganic sulfate. Crit Rev Clin Lab Sci 37, 299– 344 (2000).

4. D. Markovich, Physiological roles and regulation of mammalian sulfate transporters. Physiol Rev 81, 1499–1533 (2001).

5. S. L. Alper, A. K. Sharma, The SLC26 gene family of anion transporters and channels. Mol Aspects Med 34, 494–515 (2013).

6. Y. N. Chang et al., Structural basis for functional interactions in dimers of SLC26 transporters. Nat Commun 10, 2032 (2019).

7. E. R. Geertsma et al., Structure of a prokaryotic fumarate transporter reveals the architecture of the SLC26 family. Nat Struct Mol Biol 22, 803–808 (2015).

8. D. B. Mount, M. F. Romero, The SLC26 gene family of multifunctional anion exchangers. Pflugers Arch 447, 710–721 (2004).

9. M. R. Dorwart, N. Shcheynikov, D. Yang, S. Muallem, The solute carrier 26 family of proteins in epithelial ion transport. Physiology (Bethesda) 23, 104–114 (2008).

10. J. Zheng et al., Prestin is the motor protein of cochlear outer hair cells. Nature 405, 149–155 (2000).

11. W. Hu, A. Song, H. Zheng, Substrate binding plasticity revealed by Cryo-EM structures of SLC26A2. Nat Commun 15, 3616 (2024).

12. L. Wang, K. Chen, M. Zhou, Structure and function of an Arabidopsis thaliana sulfate transporter. Nat Commun 12, 4455 (2021).

13. Y. Alguel et al., Structure of eukaryotic purine/H(+) symporter UapA suggests a role for homodimerization in transport activity. Nat Commun 7, 11336 (2016).

14. F. Lu et al., Structure and mechanism of the uracil transporter UraA. Nature 472, 243–246 (2011).

15. C. Wang et al., Structural mechanism of the active bicarbonate transporter from cyanobacteria. Nat Plants 5, 1184–1193 (2019).

16. Q. Liu et al., Asymmetric pendrin homodimer reveals its molecular mechanism as anion exchanger. Nat Commun 14, 3012 (2023).

17. N. Shibagaki, A. R. Grossman, Probing the function of STAS domains of the Arabidopsis sulfate transporters. J Biol Chem 279, 30791–30799 (2004).

18. N. Shibagaki, A. R. Grossman, The role of the STAS domain in the function and biogenesis of a sulfate transporter as probed by random mutagenesis. J Biol Chem 281, 22964–22973 (2006).

19. S. B. Ko et al., Gating of CFTR by the STAS domain of SLC26 transporters. Nat Cell Biol 6, 343–350 (2004).

20. H. Rouached et al., Structural and functional analysis of the C-terminal STAS (sulfate transporter and anti-sigma antagonist) domain of the Arabidopsis thaliana sulfate transporter SULTR1.2. J Biol Chem 280, 15976–15983 (2005).

21. M. Babu et al., Structure of a SLC26 anion transporter STAS domain in complex with acyl carrier protein: implications for E. coli YchM in fatty acid metabolism. Structure 18, 1450–1462 (2010).

22. M. N. Chernova et al., Acute regulation of the SLC26A3 congenital chloride diarrhoea anion exchanger (DRA) expressed in Xenopus oocytes. J Physiol 549, 3–19 (2003).

23. J. Xu et al., Identification of IQGAP1 as a SLC26A4 (Pendrin)-Binding Protein in the Kidney. Front Mol Biosci 9, 874186 (2022).

24. D. N. Tippett, C. Breen, S. J. Butler, M. Sawicka, R. Dutzler, Structural and functional properties of the transporter SLC26A6 reveal mechanism of coupled anion exchange. Elife 12 (2023).

25. J. D. Walter, M. Sawicka, R. Dutzler, Cryo-EM structures and functional characterization of murine Slc26a9 reveal mechanism of uncoupled chloride transport. Elife 8 (2019).

26. X. Chi et al., Structural insights into the gating mechanism of human SLC26A9 mediated by its C- terminal sequence. Cell Discov 6, 55 (2020).

27. K. W. Huynh et al., CryoEM structure of the human SLC4A4 sodium-coupled acid-base transporter NBCe1. Nat Commun 9, 900 (2018).

28. X. Li et al., Structural basis for substrate recognition mechanism of human SLC26A7. Nat Commun 16, 7600 (2025).

29. H. Ashkenazy et al., ConSurf 2016: an improved methodology to estimate and visualize evolutionary conservation in macromolecules. Nucleic Acids Res 44, W344–350 (2016).

30. Y. Zhang et al., Molecular insights into substrate translocation in an elevator-type metal transporter. Nat Commun 15, 9665 (2024).

31. Y. Zhang et al., Structural insights into the elevator-type transport mechanism of a bacterial ZIP metal transporter. Nat Commun 14, 385 (2023).

32. C. Pang, J. Chai, P. Zhu, J. Shanklin, Q. Liu, Structural mechanism of intracellular autoregulation of zinc uptake in ZIP transporters. Nat Commun 14, 3404 (2023).

33. T. Arakawa et al., Crystal structure of the anion exchanger domain of human erythrocyte band 3. Science 350, 680–684 (2015).

34. J. Ge et al., Molecular mechanism of prestin electromotive signal amplification. Cell 184, 4669– 4679 e4613 (2021).

35. A. K. Sharma, A. C. Rigby, S. L. Alper, STAS domain structure and function. Cell Physiol Biochem 28, 407–422 (2011).

36. R. Yan et al., Human XPR1 structures reveal phosphate export mechanism. Nature 633, 960–967 (2024).

37. N. K. Khandelwal et al., The structural basis for regulation of the glutathione transporter Ycf1 by regulatory domain phosphorylation. Nat Commun 13, 1278 (2022).

38. H. N. Kankipati, M. Rubio-Texeira, D. Castermans, G. Diallinas, J. M. Thevelein, Sul1 and Sul2 sulfate transceptors signal to protein kinase A upon exit of sulfur starvation. J Biol Chem 290, 10430–10446 (2015).

39. S. Q. Zheng et al., MotionCor2: anisotropic correction of beam-induced motion for improved cryo-electron microscopy. Nat Methods 14, 331–332 (2017).

40. A. Punjani, J. L. Rubinstein, D. J. Fleet, M. A. Brubaker, cryoSPARC: algorithms for rapid unsupervised cryo-EM structure determination. Nat Methods 14, 290–296 (2017).

41. P. Emsley, B. Lohkamp, W. G. Scott, K. Cowtan, Features and development of Coot. Acta Crystallogr D Biol Crystallogr 66, 486–501 (2010).

42. P. V. Afonine et al., Real-space refinement in PHENIX for cryo-EM and crystallography. Acta Crystallogr D Struct Biol 74, 531–544 (2018).

43. G. C. P. van Zundert, N. W. Moriarty, O. V. Sobolev, P. D. Adams, K. W. Borrelli, Macromolecular refinement of X-ray and cryoelectron microscopy structures with Phenix/OPLS3e for improved structure and ligand quality. Structure 29, 913–921 e914 (2021).

44. E. C. Meng et al., UCSF ChimeraX: Tools for structure building and analysis. Protein Sci 32, e4792 (2023).

45. E. F. Pettersen et al., UCSF ChimeraX: Structure visualization for researchers, educators, and developers. Protein Sci 30, 70–82 (2021).

