## supplementary figure for "Molecular Structure of high affinity sulfate transporter from endophytic fungus *Serendipita indica*"

Nitesh Kumar Khandelwal: khandelwal@ohsu.edu

Atul K Johri: akjohri14@yahoo.com

Robert M. Stroud: robertstroud111@gmail.com


**This PDF file includes:**
**Figures S1 to S7**
**Tables S1**
**SI References**

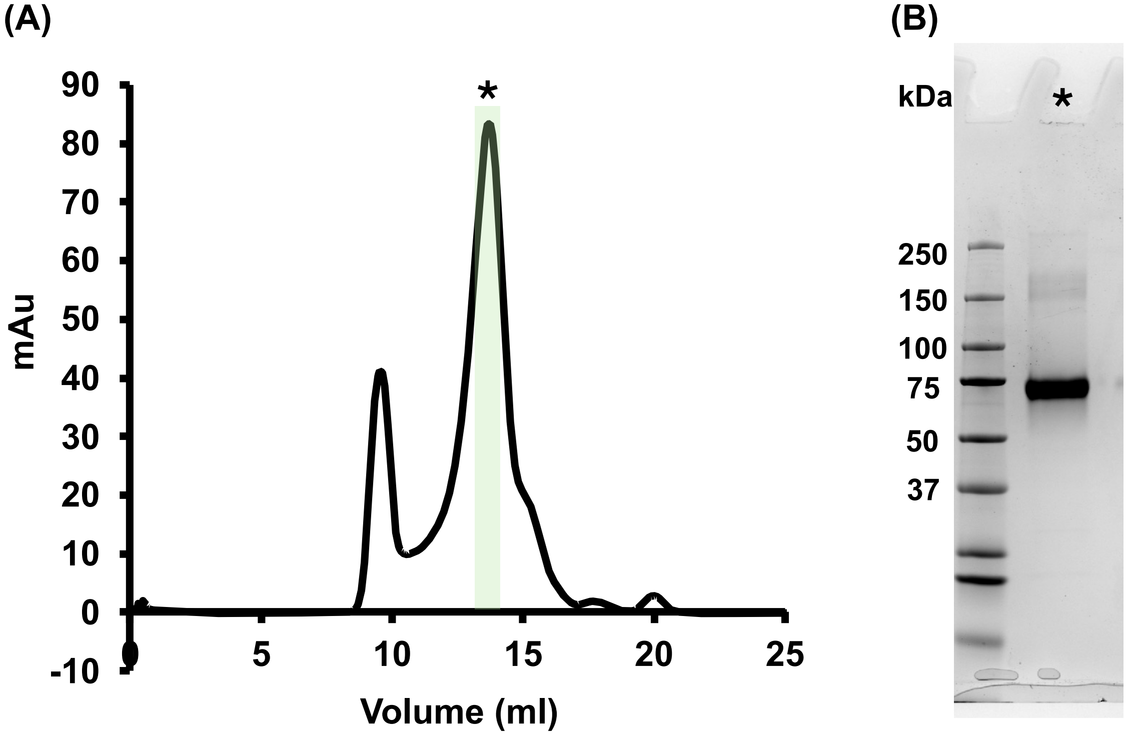


**Fig. S1. Purification of SiSulT. (A)** Size-exclusion chromatogram of SiSulT in Superose 6 Increase 10/300 column. Highlighted peak fraction of chromatogram used for structure determination and biochemical assays. **(B)** SDS-PAGE profile of purified SiSulT showing a single band around 75 kDa.

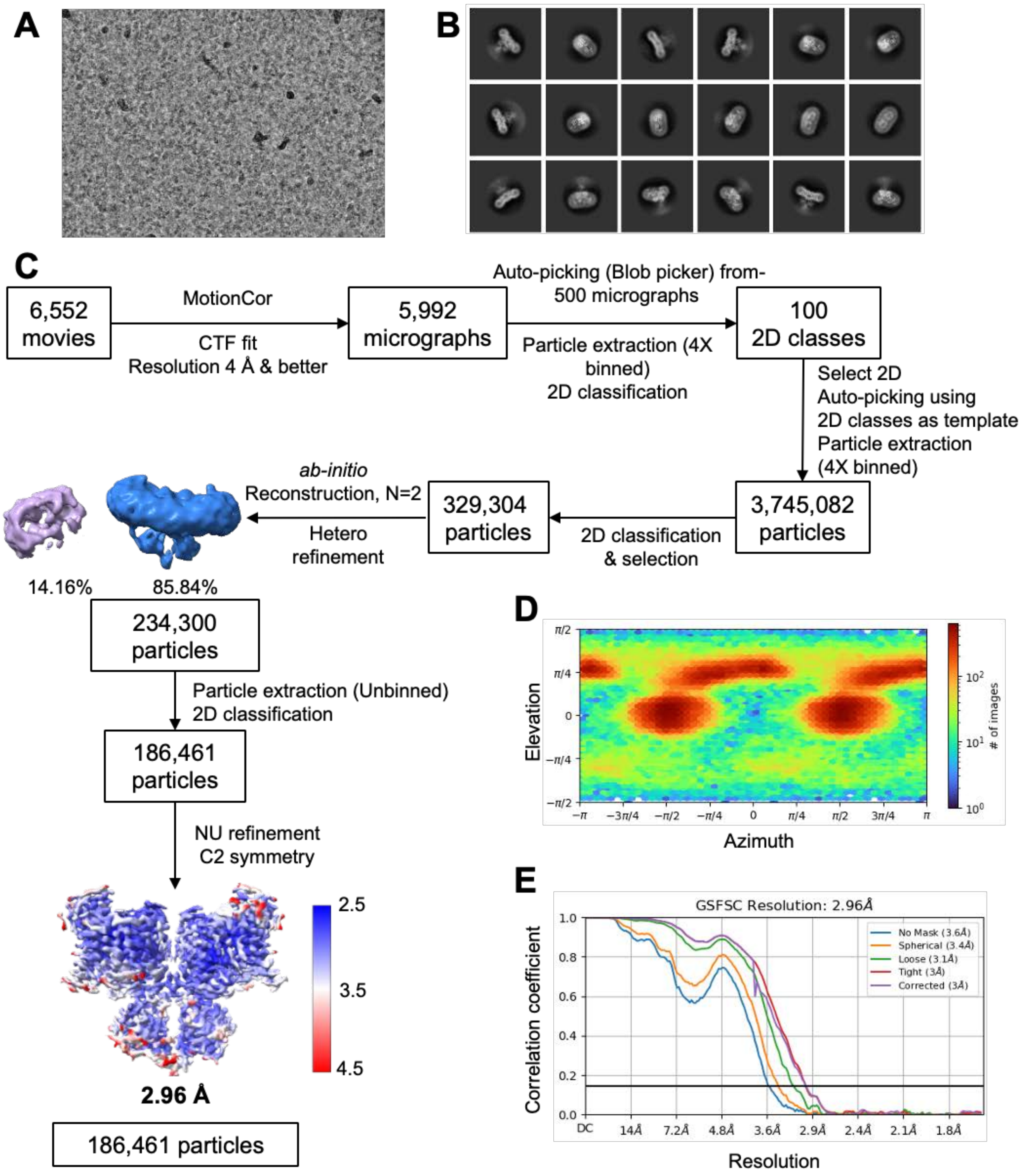


**Fig. S2. Cryo-EM data processing for apo-SiSulT**. **(A)** A representative micrograph of apo-SiSulT. **(B)** Representative 2D class averages. **(C)** Cryo-EM data processing pipeline for apo-SiSulT in CryoSPARC, along with the final map with a resolution of 2.96 Å, also showing local resolution. **(D)** Euler angle heatmaps. **(E)** Gold-standard Fourier shell correlation (GSFSC) curve for the final map.

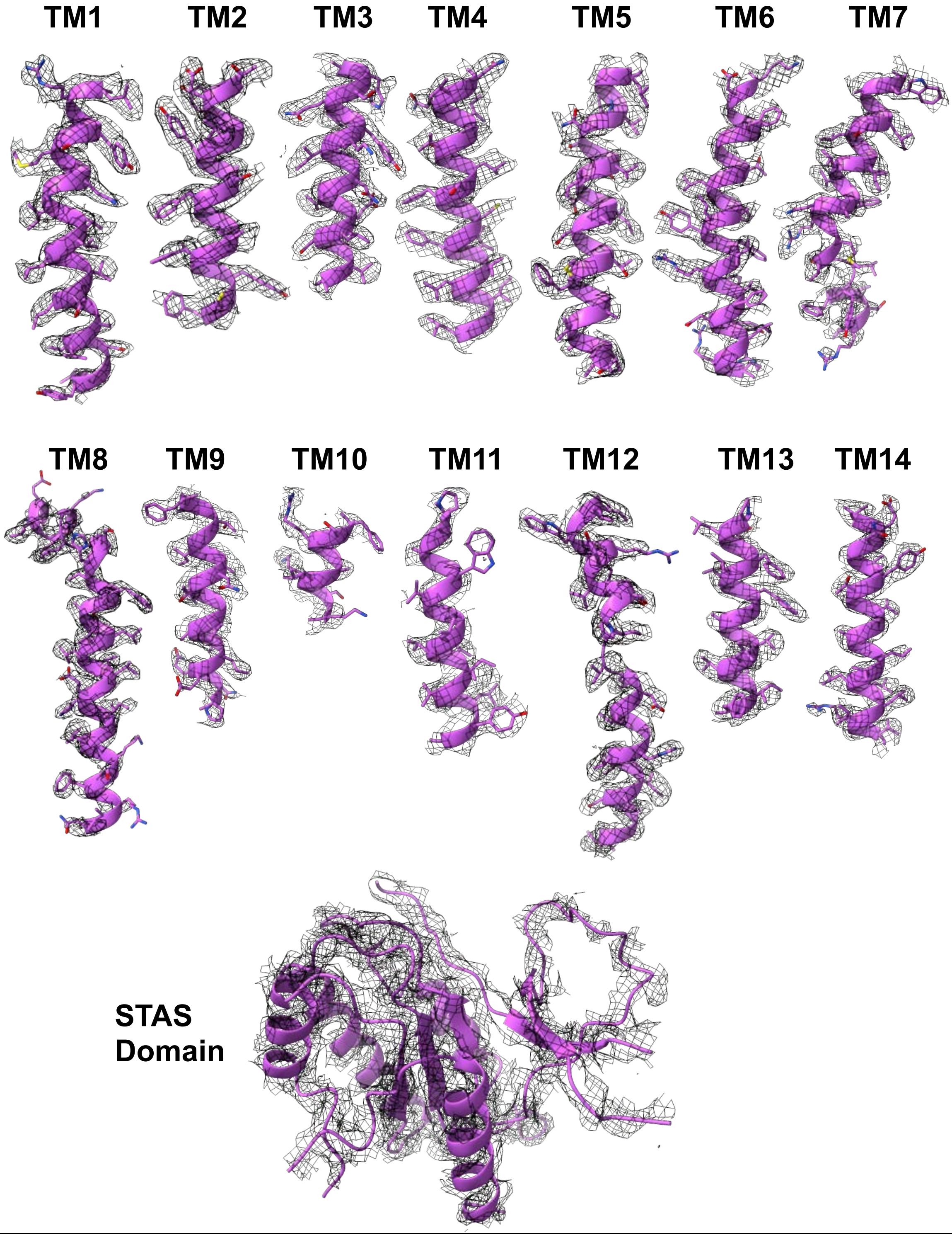


**Fig. S3. Apo-SiSulT structure representative densities. Cryo-EM densities of** transmembrane helices and the STAS domain for apo SiSulT with corresponding model.

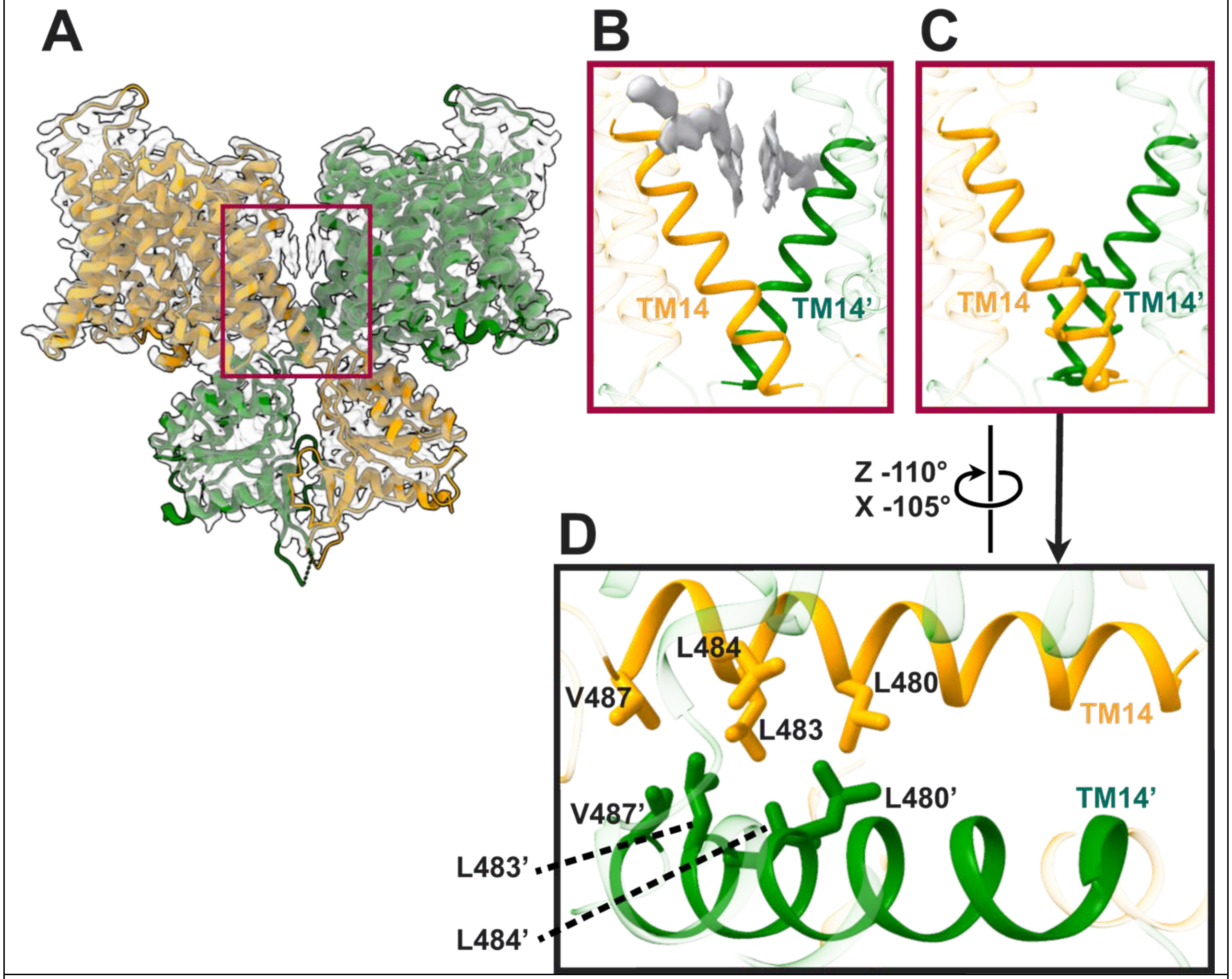


**Fig. S4. Interaction between transmembrane domain of protomers.** **(A)** Map and model of apo SiSulT. Map is in grey colour, protomer 1 in orange and protomer 2 in green colour. **(B)** Close-up of the boxed region between protomer dimer showing presence of lipidic density between protomer (TM14) in upper region. **(C)** Hydrophobic interaction network between transmembrane helices 14 of both protomer in the lower region. **(D)** Rotation of panel C by −110° around the z axis and −105° around the x. Interacting residues side chains are shown as stick. A prime (′) marks residues of the protomer B.

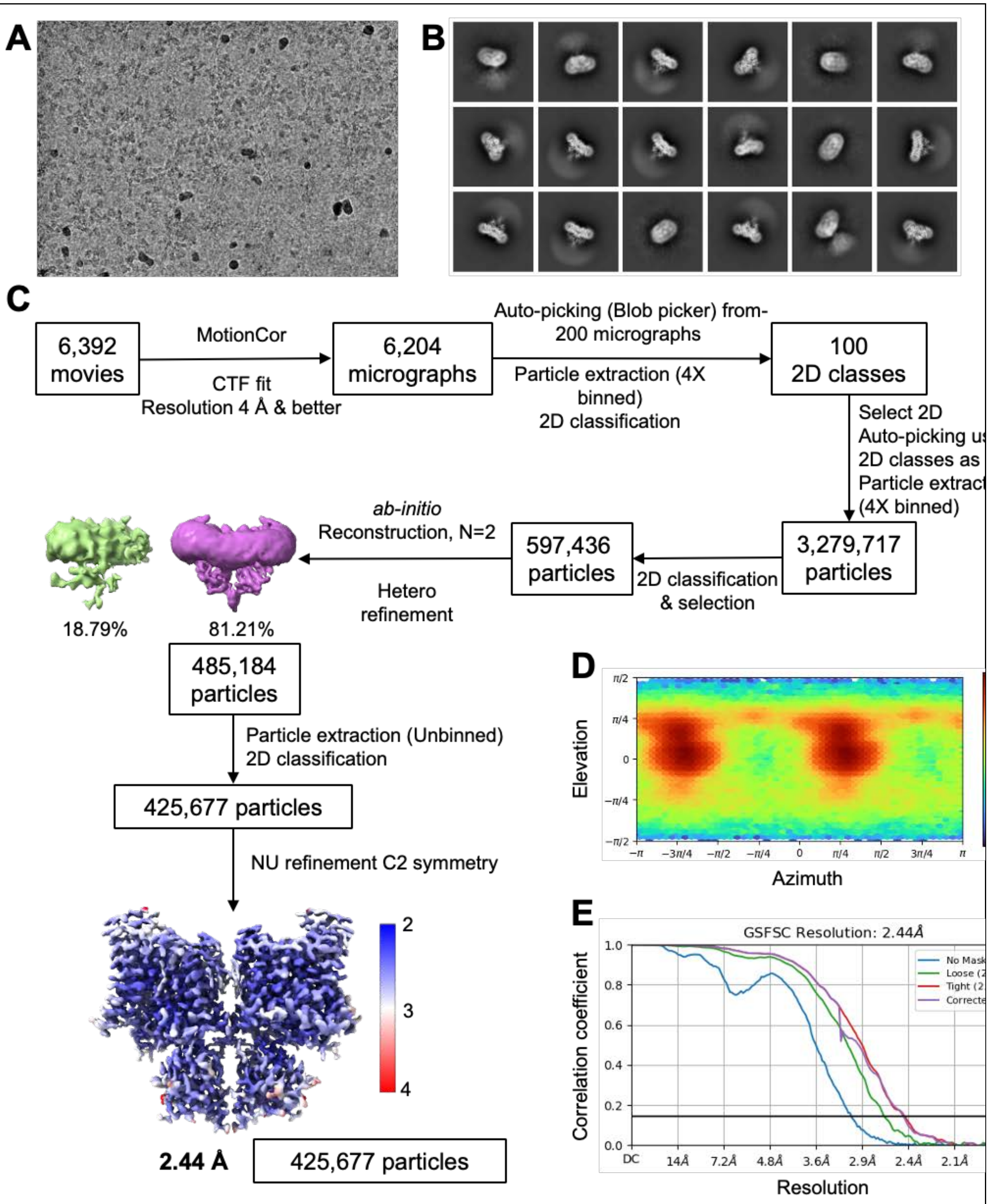


**Fig. S5. Cryo-EM data processing for sulfate-bound SiSulT**. **(A)** A representative micrograph of sulfate-bound SiSulT. **(B)** Representative 2D class averages. **(C)** Cryo-EM data processing pipeline in CryoSPARC, along with the final map with a resolution of 2.44 Å, also representing local resolution. **(D)** Euler angle heatmaps. **(E)** Gold-standard Fourier shell correlation (GSFSC) curve for the final map.

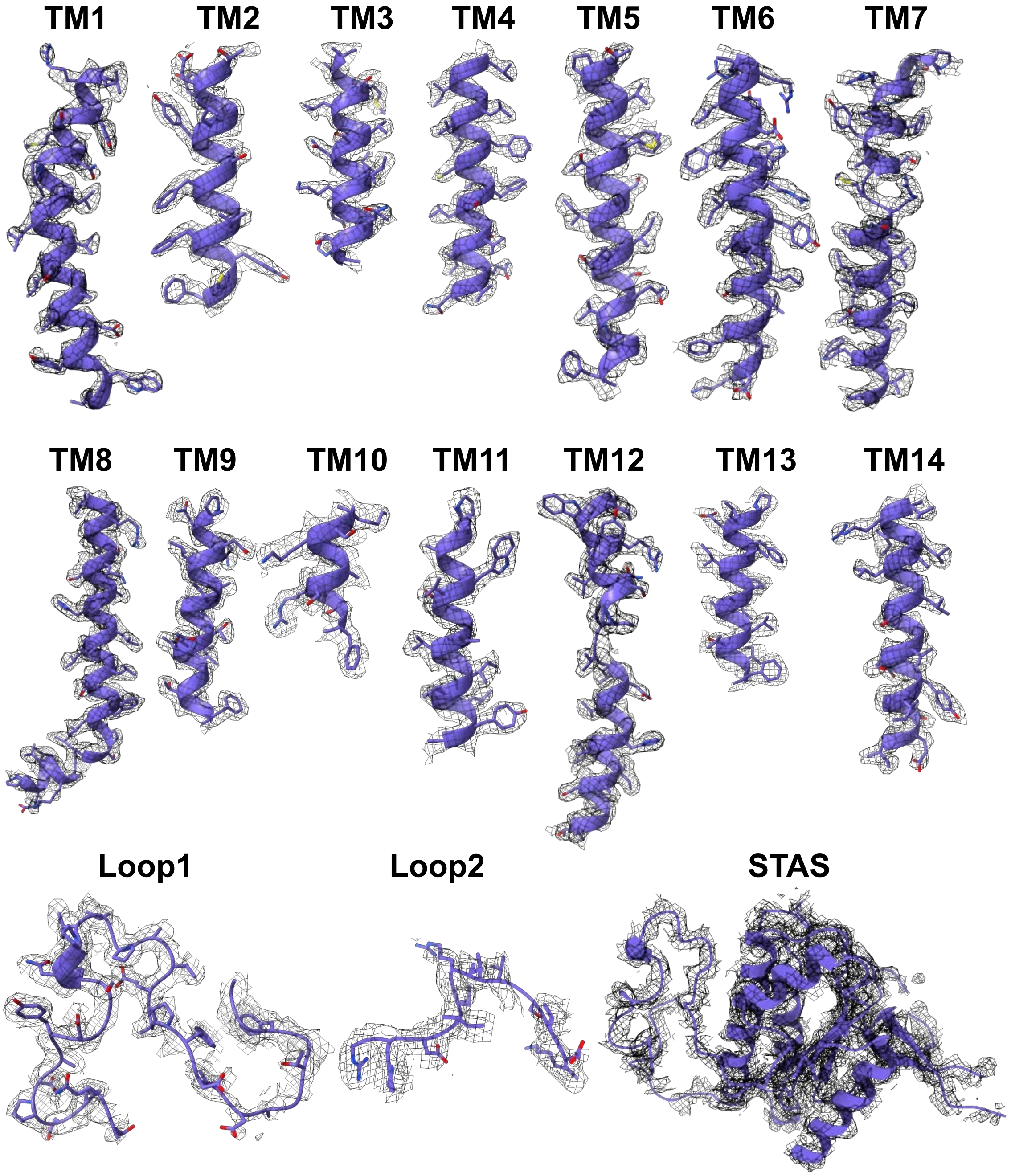


**Fig. S6. Cryo-EM density map of SiSulT in the sulfate-bound structure, showing overall map quality.**

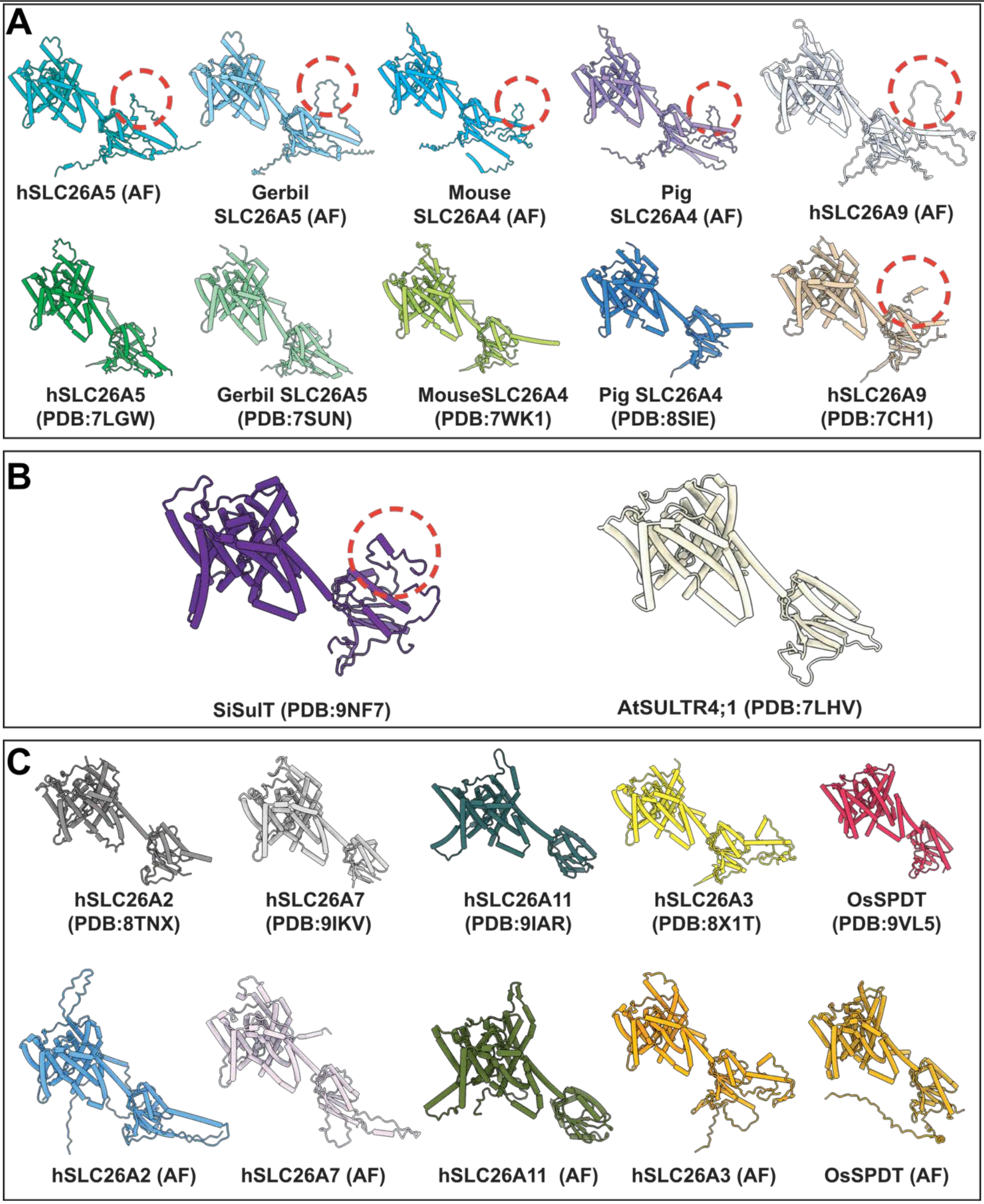


**Fig. S7. Comparison of loop region in STAS domain with in SISult otholouges.** Cylinder-cartoon views of single protomers from experimental SLC26/SulP structures (PDB ID) and AlphaFold (AF) models of the same or related proteins. Dashed red circles mark the flexible loop of the STAS domain. **(A)** Protein with loop in STAS domain as shown in predicted AlphaFold model but didn’t resolve in experimental structure hSLC26A5 (PDB 7LGW) (1), gerbil SLC26A5 (PDB 7SUN) (2), mouse SLC26A4 (PDB 7WK1) (3), pig SLC26A4 (PDB

8SIE) (4), and hSLC26A9 (PDB 7CH1) (5). **(B)** SiSult structure showing loop in STAS domain (left hand), and its orthologue in plant AtSULTR4;1 (PDB 7LHV) (6) (right hand) **(C)** SLC26 members don’t have loop in STAs domain similar to plant AtSULTR4;1. Human SLC26A2 PDB 8TNX (7); AF), SLC26A7 (PDB 9IKV (8); AF), SLC26A11 (PDB 9IAR (9); AF), hSLC26A3 (PDB 8X1T), and OsSPDT (PDB 9VL5 (10); AF),. AF models were taken from the AlphaFold Protein Structure Database (11). Species: Si, *Serendipita indica*; At, *Arabidopsis thaliana*; Os, *Oryza sativa*; h, *Homo sapiens*.

**Table S1: Cryo-EM data collection, refinement, and validation statistics for SiSulT structures**.

| Structure | Apo | Sulfate-bound |
|---|---|---|
| **PDB** | 9NGZ | 9NF7 |
| **EMDB** | EMD-49397 | EMD-49347 |
| **Data collection and processing** | | |
| Magnification | 105,000 | 105,000 |
| Voltage (kV) | 300 | 300 |
| Electron exposure (e–/Å2) | ~47 | ~47 |
| Defocus range (μm) | −1 to -2.5 | −1 to -2.5 |
| Pixel size (Å) | 0.8189 | 0.8189 |
| Symmetry imposed | C2 | C2 |
| Initial particle (no.) | 3,745,082 | 3,279,717 |
| Final particle (no.) | 186,461 | 425,677 |
| Map resolution (Å) | 2.96 | 2.44 |
| FSC threshold | 0.143 | 0.143 |
| **Model composition** | | |
| Chains | 2 | 6 |
| Non-hydrogen atoms | 9398 | 10076 |
| Protein residues | 1218 | 1302 |
| Ligand | - | 2 |
| Water | - | 2 |
| **RMS deviations** | | |
| Bond lengths (Å) | 0.005 | 0.005 |
| Bond angles (°) | 0.749 | 0.721 |
| **Validation** | | |
| MolProbity score | 1.49 | 1.66 |
| Clashscore | 4.52 | 5.45 |
| Rotamer outliers (%) | - | 0.19 |
| **Ramachandran plot** | | |
| Favored **(%)** | 96.17 | 94.62 |
| Allowed **(%)** | 3.83 | 5.38 |
| Disallowed **(%)** | - | - |

### References


1. J. Ge *et al.*, Molecular mechanism of prestin electromotive signal amplification. *Cell* **184**, 4669–4679 e4613 (2021).
2. C. Butan *et al.*, Single particle cryo-EM structure of the outer hair cell motor protein prestin. *Nat Commun* **13**, 290 (2022).
3. Q. Liu *et al.*, Asymmetric pendrin homodimer reveals its molecular mechanism as anion exchanger. *Nat Commun* **14**, 3012 (2023).
4. L. Wang *et al.*, Mechanism of anion exchange and small-molecule inhibition of pendrin. *Nat Commun* **15**, 346 (2024).
5. X. Chi *et al.*, Structural insights into the gating mechanism of human SLC26A9 mediated by its C-terminal sequence. *Cell Discov* **6**, 55 (2020).
6. L. Wang, K. Chen, M. Zhou, Structure and function of an Arabidopsis thaliana sulfate transporter. *Nat Commun* **12**, 4455 (2021).
7. W. Hu, A. Song, H. Zheng, Substrate binding plasticity revealed by Cryo-EM structures of SLC26A2. *Nat Commun* **15**, 3616 (2024).
8. X. Li *et al.*, Structural basis for substrate recognition mechanism of human SLC26A7. *Nat Commun* **16**, 7600 (2025).
9. B. T. Kuhn *et al.*, SLC26A11 is an atypical solute carrier with dual transport-channel function mediating lysosomal sulfate transport. *Nat Commun* **17** (2026).
10. H. He *et al.*, Structural and dynamic insights into SPDT for phosphorus allocation in rice. *Sci China Life Sci* **69**, 3659–3671 (2026).
11. J. Jumper *et al.*, Highly accurate protein structure prediction with AlphaFold. *Nature* **596**, 583–589 (2021).
